# Shake it off: American paddlefish cranial kinematics suggest intermittent inertial backwashing to clear their filter surfaces

**DOI:** 10.64898/2026.12.30.777492

**Authors:** Ilias Kotoulas, Lukas Hageneder, Kristina Schreiber, Pim G. Boute, Eize J. Stamhuis, Sam Van Wassenbergh

## Abstract

Ram-suspension feeders must clear food accumulated on their gill rakers for subsequent swallowing, but the mechanisms underlying filter clearing remain unknown. Here, we quantified cranial kinematics during presumed filter-clearing events in ram-feeding American paddlefish (*Polyodon spathula*) individuals. The observed sequence comprised stereotypical cycles of mouth opening and closing, combined with large-amplitude depressions and elevation of the hyoid. Sequential depression of the mandible, hyoid and branchiostegal membrane followed a typical anterior-to-posterior expansion pattern, suggesting that flow reversal relative to the head is unlikely. Instead, we propose that impulsive branchial basket movements accelerate the gill rakers, generating inertial backflow relative to the filter surfaces, similar to shaking a sieve underwater, and dislodging accumulated food. This suggests that inertial effects may offer a way to clear branchial filters without reversing flow relative to the head in ram-suspension feeders.

## Introduction

Suspension feeding requires efficient separation of food particles from large volumes of water while preventing excessive accumulation of food on the filtering structures (Hamann & Blanke, 2022, Sanderson, 2024). Suspension-feeding fishes consume large numbers of small, suspended food items, such as plankton and detritus (Sanderson, 2024). These food particles are commonly intercepted by the branchial filtration apparatus, which is composed of the gill arches and gill rakers (Fig. 1; Sibbing, 1986; Provini et al., 2022). In ram-suspension feeders, such as paddlefish, mobulids, and basking sharks, filtration occurs during forward swimming with the mouth wide open, allowing large volumes of water to pass through the gill arch system (Sanderson et al 2016). The separation of food particles from the water passing through the branchial filtration apparatus involves hydrodynamic mechanisms such as cross-flow and ricochet filtration, which transport particles across multiple gaps and pores in the branchial apparatus (Divi et al., 2018; Van Wassenbergh and Sanderson, 2023; Kahane-Rapport et al., 2025). Nevertheless, deposition on the gill rakers appears unavoidable, particularly in the posterior regions of the buccopharynx (Witkop et al., 2023; Hamann et al., 2023). In paddlefish, food accumulates mostly at the base of the comb-like gill-raker series (Rosen and Hales, 1981), close to the gill arches (Fig. 1; Sanderson et al., 2016).

**Fig. 1.**
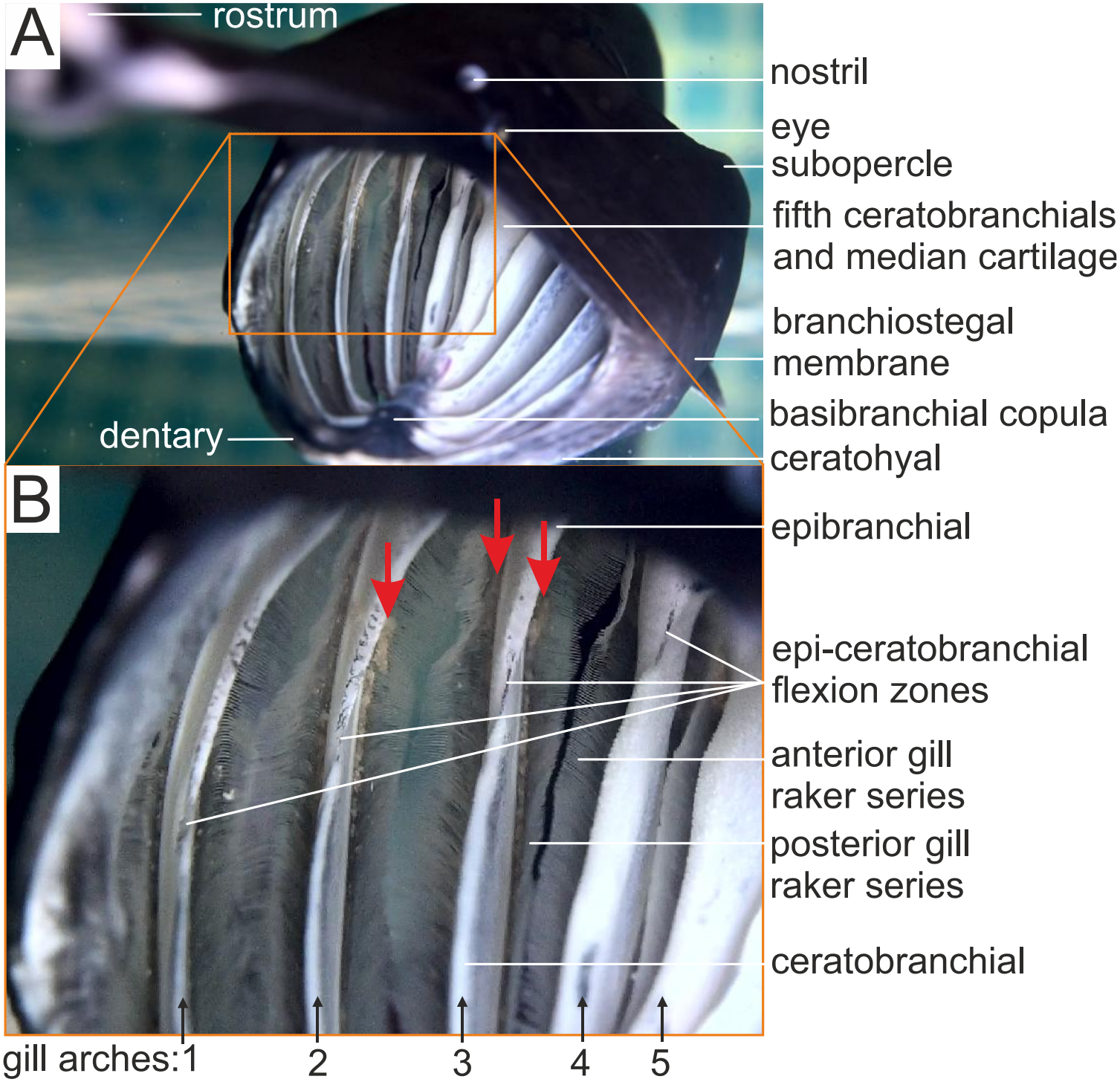
American paddlefish cranial morphology and sites of food accumulation on the gill rakers during ram-filter feeding. (A) Frontal view with the orange rectangle indicating the region enlarged in (B). (B) Close-up of the branchial arches showing food deposits (red arrows), the anterior and posterior gill-raker series, and the epi-ceratobranchial flexion zones which serve as hinges in each branchial arch.

Clearing food from the gill rakers is necessary to prevent clogging of the filtration apparatus and to facilitate transport of the retained food towards the oesophagus, but how ram-suspension feeders accomplish this remains unknown. In non-ram-feeding fishes, such as carp and tilapia, filter clearing is known to involve backwashing: expansion of the head while the mouth is initially closed draws water in through the opercular slits, which then flows anteromedially over the gills and gill rakers (Ballintijn et al., 1972; Callan and Sanderson, 2007; Weller et al., 2017; Provini et al., 2022). These flows oppose the normal direction of flow through the head and reposition food more medially within the buccopharynx, from where it can be transported towards the oesophagus (Sibbing, 1986; Provini et al., 2022). Whale sharks, which are ram-filter feeders, have also been reported to exhibit ‘coughing’, during which food particles are displaced forward or even expelled from the mouth, consistent with a reversal of flow direction (Nelson and Eckert, 2007; Motta et al., 2010). Backwashing has been associated with a posterior-to-anterior wave of head expansion (Van Wassenbergh et al., 2016), in contrast to the typical anterior-to-posterior (rostrocaudal) expansion wave during suction feeding (Day et al., 2015). However, to our knowledge, kinematics of cranial elements associated with filter clearing have not been investigated quantitatively in ram-suspension-feeding fishes.

To understand how a specialised filter organ of a ram-suspension-feeding fish species is cleared, we investigate cranial movements involving sequential openings and closings of the mouth that can be observed intermittently in the American paddlefish (*Polyodon spathula;* Walbaum, 1792) during feeding (Sanderson et al. 1994). These movements have been referred to as ‘prey processing’ acts and are most likely involved in clearing the animal’s filter surfaces (Sanderson et al., 1994). Two mechanically distinct mechanisms could generate flow-induced transport of particles away from the gill rakers (i.e. backwashing). First, the flow direction relative to the fish’s head could be reversed, as in backwashing described in carp and tilapia. This would be identifiable as a reversed cranial expansion wave, accompanied by appropriately timed closure of the mouth (Van Wassenbergh et al., 2016). Alternatively, the flow direction relative to the gill rakers could be reversed by rapidly accelerating the gill rakers themselves. This would be analogous to shaking a sieve underwater, with inertial effects causing food particles to move away from the gill rakers. By analysing jaw, hyoid, and branchiostegal kinematics, we investigate whether the observed movements indicate backwashing generated by flow reversal relative to the head, by inertial effects from acceleration of the filter surfaces, or by a combination of both mechanisms.

## Materials and methods

Two American paddlefish (*Polyodon spathula*) individuals originating from local ornamental pond-fish trade were used for a videography-based analysis of cranial kinematics, focusing on the cranial movements occurring intermittently between ram-filter-feeding bouts (Movie 1). The first individual was smaller (0.32 m total length), housed in a large (∼4750 L) hexagonal tunnel tank (Briek et al., 2018) and transferred periodically for a short time to a ∼500 L flow tunnel (flow speed 0.2 m s^-1^) where it was fed thawed *Cyclops* sp. (Ruto Frozen Fishfood). Videos of this individual were taken in full HD at 30 frames per second with a Samsung A54, both from a lateral view (N = 7 sequences analysed) and from a ventral view (*N* = 2 sequences analysed). The second individual was larger (0.67 m total length), housed in a circular pool of 2.5 m diameter and 0.4 m depth of stationary water, where videos were taken in 4K at 30 frames per second with a Nikon Z7 camera inside a partly submerged open-top glass box with a mirror at 45° underneath. This setup allowed only lateral-view videos (*N* = 3 sequences analysed), recorded when feeding on thawed *Cyclops*. Additionally, high-resolution photographs of food accumulation positions along the gill rakers during feeding were made using the same submerged box setup and Nikon camera (Fig. 1). Morphological reconstructions were based on a CT scan of one preserved specimen performed on the University of Antwerp’s FlexCT scanner (Tescan UniTom XL), and skeletal segmentations performed in Dragonfly (Comet Group) under their Academic License Program. Animal housing, handling, and experimentation procedures were approved by the Animal Welfare Body of the University of Groningen and by the University of Antwerp’s committee for animal testing (ECD-file 2023-17).

Seven anatomical landmarks were tracked frame-by-frame in the lateral-view videos (Fig. 2A,F), and eight in the ventral-view videos (Fig. 2K), using XMALab software (Knörlein et al., 2016). Landmarks on the eye (‘1’ in Fig. 2A) and cranial roof (‘2’ and ‘3’ in Fig. 2A) were used to define a moving orthogonal reference frame, with its origin at the centre of the eye and its x-axis pointing rostrally. For the ventral-view videos, the origin of the moving orthogonal reference frame was defined as the centroid of the left and right eye landmarks (‘1’ and ‘4’ in Fig. 2K), and the x-axis was oriented rostrally along the midsagittal plane, determined from the least-squares slope of landmarks ‘2’, ‘3’, ‘5’ and ‘6’. All landmark coordinates were then recalculated relative to these anatomical reference frames, such that the x-axis represented the posterior-to-anterior direction and the y-axis represented the ventral-to-dorsal direction in lateral views or the lateral-to-medial direction in ventral views. High-frequency noise in the landmark coordinate time series was reduced using a fourth-order, zero-phase-shift Butterworth filter with a cut-off frequency of 5 Hz, implemented as a VBA macro in Microsoft Excel (Van Wassenbergh et al., 2005). Time zero was defined as one frame before the first visible mouth opening in lateral views or one frame before the first visible pectoral girdle retraction in ventral views. This allowed the motion sequences to be temporally aligned and mean kinematic profiles to be calculated (Fig. 2).

**Fig. 2.**
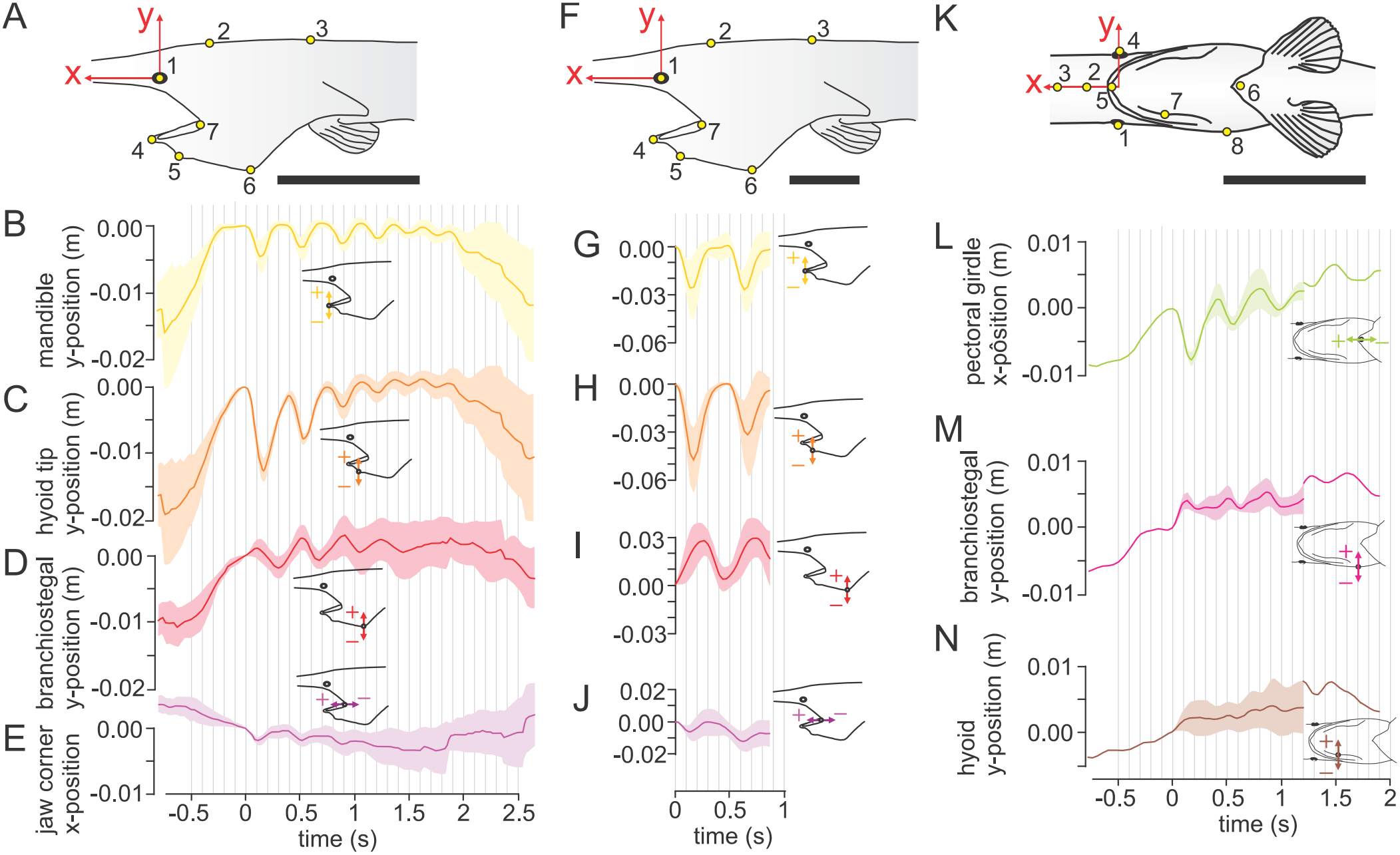
Cranial kinematics during presumed filter-clearing movements in two filter-feeding American paddlefish individuals. (A,F) Anatomical landmarks tracked in lateral views of the smaller and larger individuals, respectively; (K) landmarks tracked in ventral view of the smaller individual. Red axes indicate the moving anatomical reference frames. Scale bars, 50 mm. (B–E,G–J) Mean kinematic profiles from lateral-view sequences of the smaller individual (N=7) and larger individual (N=3), respectively, whereby (B,G) track landmark 4, (C,H) track landmark 5, (D,I) track landmark 6, and (E,J) track landmark 7. (L–N) Mean profiles from ventral-view sequences of the smaller individual (N=2), whereby (L) tracks landmark 6, (M) tracks landmark 8, and (N) tracks landmark 7. Shaded areas indicate ±1 SD for lateral-view profiles and the range of the two profiles for ventral-view profiles.

## Results and Discussion

The presumed filter-clearing events involved a cranial motion sequence that was relatively stereotyped within each individual (Fig. 2). As previously described by Sanderson et al. (1994), the sequence consisted of several cycles of mouth opening and closing (Fig. 2B,G; Movie 1). The amplitude of these mandibular movements gradually decreased throughout the sequence, after which the fish returned to its wide-open-mouthed filtering posture. The cycles lasted 0.31 ± 0.06 s (mean ± SD) in the smaller individual housed in the flow tank (Fig. 2B–D) and 0.44 ± 0.02 s in the larger individual in still water (Fig. 2G–I). The number of cycles varied from 5 to 8 across the analysed sequences. During these cycles, the mouth corners showed only limited protraction or retraction (Fig. 2E,J), suggesting that the suspensorium (hyomandibula; Fig. 3A) remained relatively stable before being protruded to reopen the mouth widely (Fig. 2B,E; time > 1.75 s) and resume filter feeding.

**Fig. 3.**
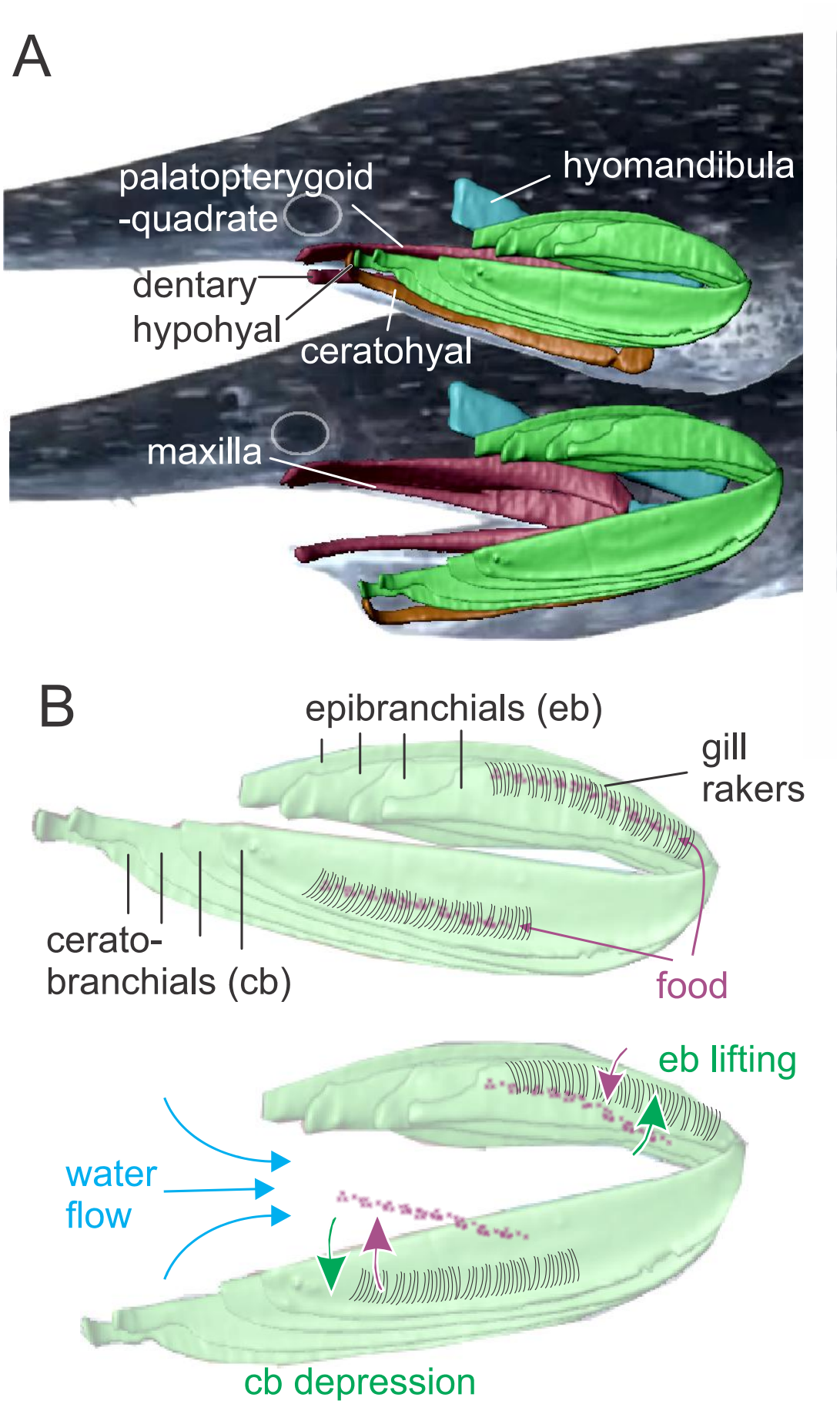
Morphological basis and hypothesised inertial mechanism of filter clearing in American paddlefish. (A) Three-dimensional anatomical reconstruction showing the branchial arches (only showing arches 1 to 4; green), suspensorium (hyomandibula; blue), hyoid (hypohyal and ceratohyal; orange), mandibular arch (dentary, maxilla, palatopterygoid and quadrate; wine red) in medial view. (B) Proposed inertial filter-clearing mechanism. The nearly horizontal branchial arches undergo ventral depression of the ceratobranchials (cb) and dorsal lifting of the epibranchials (eb), potentially displacing the gill rakers relative to the food accumulated on them and generating backflow relative to the filter surfaces.

Hyoid depression and elevation were the most conspicuous movements (Fig. 2C,H) and therefore presumably play an important role in filter clearing. The averaged vertical movement of the hyoid, quantified by tracking its anterior tip (distal ceratohyal and hypohyal region; see also Fig. 3A), has approximately twice the amplitude of that of the mandibular tip (Fig. 2C,H vs. 2B,G). Because the hyoid is morphologically connected to the anterior side of the basibranchial copula (Fig. 3A; Grande and Bemis, 1991; Smith et al., 2015), hyoid motion is coupled to the movement of the basibranchials and, thereby, also to that of the hypobranchials and ceratobranchials (Fig. 3B) of the branchial arches (Fig. 3A). At the onset of mandibular depression, the hyoid and branchial arches initially lagged behind the ventral movement of the mandible, but shortly thereafter they contributed to ventral depression of the buccopharyngeal cavity floor (Movie 1). During the first cycle, hyoid depression speed reached 0.12 ± 0.01 m s^−1^ in the smaller individual (Fig. 2A,C) and 0.44 ± 0.16 m s^−1^ in the larger individual (Fig. 2F,H). Subsequent hyoid elevation was consistently slower 0.067 ± 0.016 and 0.34 ± 0.11 m s^−1^ in the smaller and larger individual, respectively. Together, the large amplitude and fast depression of this coupled hyoid–branchial motion suggest that branchial arch movements contribute to filter clearing, particularly during the depression phase.

Because the motion sequence of the mandible, hyoid and branchiostegal membrane follows the characteristic anterior-to-posterior expansion and compression pattern of suction feeding, flow reversal within the buccopharyngeal cavity appears unlikely. Indeed, peak mandibular depression occurs first, followed shortly by peak hyoid depression (24 ± 16 ms and 22 ± 19 ms after peak mandibular depression for the first cycle in, respectively, the smaller and larger individual) and, subsequently, peak branchiostegal membrane depression (0.28 ± 0.04 s and 0.43 ± 0.03 s after peak hyoid depression) (Fig. 2B,C,D & 2G,H,I). This anterior-to-posterior expansion wave is consistent with the typical kinematic progression during suction feeding, in which water enters through the mouth and subsequently exits through the opercular slits (Muller et al., 1984). Pectoral girdle retraction also appears to play an important role in generating depression of the buccopharyngeal cavity floor (Fig. 2L), as is characteristic of generalized suction-feeding kinematics (Camp et al., 2020; Jimenez et al., 2023). Shortly after the onset of pectoral girdle retraction, the branchiostegal membranes adduct (Fig. 2M), presumably closing the gill slits and preventing water inflow from the posterior direction. No clear abduction or adduction of the hyoid was observed (Fig 2N), suggesting that hyoid and branchial basket movements occur predominantly in the sagittal plane.

Together, these kinematic patterns suggest that paddlefish may exploit the inertia of food particles and surrounding water by rapidly accelerating the filter surfaces away from the food, thereby dislodging food from the gill rakers and resuspending it in the mouth cavity (cf. the shaking-sieve analogy). CT-scan-based reconstructions fitted to the video outlines indicate that both the ceratobranchials and epibranchials initially (at t = 0 s) lie in an approximately horizontal orientation (Fig. 3). Although their precise movements could not be determined, substantial ventral acceleration of the ceratobranchials is likely. The movement of the epibranchials is less clear, but may involve dorsal displacement of their posterior ends (Fig. 3). We hypothesise that these gill arch movements displace the gill rakers away from accumulated food, generating a backflow relative to the moving gill rakers. Once food is dislodged from its accumulation sites on the gill rakers, intraoral flows directed posteriorly through the buccopharynx may transport it further back into the pharynx.

In addition to the cyclical cranial movements described here, lateral head yaw during swimming has previously been shown to contribute to particle transport from the gill rakers (Haines and Sanderson, 2017). While Haines and Sanderson (2017) did not explicitly interpret this particle transport in terms of inertial effects, such effects may also contribute to the mechanism. However, the food accumulations observed in Fig. 1 were not dislodged during these movements, suggesting that head yaw alone is insufficient to clear such accumulations. Food dislodgement may also involve movements of the gill rakers themselves. Muscular and elastic fibres at their bases, where they attach to the branchial arch wall, regulate gill-raker positioning within the interbranchial space during and after feeding (Imms, 1904). However, the role of such potential movements in filter clearing remains unclear, as the gill rakers were not visible during the backwashing phase.

In conclusion, our observations suggest that American paddlefish clear food accumulated on their gill rakers using a mechanism distinct from that employed by carps and tilapias, in which water is directed antero-medially through the opercular region (Ballintijn et al., 1972; Sibbing et al., 1986; Weller et al., 2017; Provini et al., 2022). We hypothesise that, in ram-suspension feeders, continued forward swimming makes reversing the ongoing posterior flow relative to the head mechanically challenging and potentially energetically costly. Instead, paddlefish appear to employ a sequence of impulsive movements of the mandible, hyoid and branchial arches, accompanied by suction flows in the conventional posterior direction. The nearly horizontal orientation of the branchial arches at the onset of these movements may facilitate the dislodgement of accumulated food through ventral and dorsal acceleration of the ceratobranchial and epibranchial filter surfaces, respectively. These findings raise the possibility that inertial effects provide an alternative means of clearing filter surfaces in ram-suspension feeders, and highlight the need to investigate how branchial kinematics interact with intraoral flow to achieve this process.

## Acknowledgements

At the University of Groningen, we thank Josien A. Janssen and Peter Boelen for providing technical support, animal handling, and animal caretaking. In addition, we thank the Faculty Animal Care Service staff of the Linnaeusborg Animal Facility for animal caretaking. At the University of Antwerp, we thank Jorrit Mertens and Jan Scholliers for technical support and animal caretaking, and Joaquim Sanctorum of the DynXLab core facility for his technical support with CT scanning. We thank Peter Aerts, Els Dubois, and Genevieve Diedericks for project management.

## Competing interests

The authors declare no competing or financial interests.

## Author contributions

Conceptualization: I.K., L.H., K.S., P.G.B., E.J.S., S.V.W.; Methodology: I.K., L.H., K.S., P.G.B., E.J.S., S.V.W; Software: I.H., L.H., S.V.W.; Formal analysis: I.H., L.H., S.V.W.; Investigation: I.K., L.H., P.G.B.; Writing - original draft: I.K., L.H., S.V.W.; Writing - review & editing: I.K., L.H., K.S., P.G.B., E.J.S., S.V.W.; Project administration: E.J.S., S.V.W.; Funding acquisition: P.G.B., E.J.S., S.V.W.

## Funding

The study was funded by the European Union (grant no. HORIZON-MSCA-2021-DN Project 101073100 Nature4Nature).

## Data availability

The data supporting this study’s findings are openly available in Figshare (Kotoulas et al. 2026). The dataset includes the video-derived image stacks, raw XMALab landmark-tracking exports, scale factors, and processed kinematic data.

## Figure Legends

**Movie 1 - Caption**

Cranial movements during presumed filter clearing in American paddlefish (*Polyodon spathula*). The movie first shows the feeding sequence at real-time speed, followed by slow-motion playback with the anatomical landmarks used for kinematic analysis overlaid on the lateral- and ventral-view recordings.

## Notes

https://doi.org/10.6084/m9.figshare.35497993

### Competing Interest Statement

The authors have declared no competing interest.

